# Estimating cardiac sympathetic and parasympathetic indices with physiology-informed neural autonomic disentanglement

**DOI:** 10.64898/2026.12.07.772075

**Authors:** Muhammad Nabeel Amin, Dariush Ebrahimi, Jackson Hedegaard, Zhiqiang Sha

## Abstract

Heart rate variability is widely used to assess cardiac autonomic regulation, yet conventional frequency-domain measures have limited ability to distinguish sympathetic and parasympathetic influences. Here, we developed physiology-informed neural autonomic disentanglement (PINAD), a neural network framework for estimating cardiac sympathetic (CSI) and parasympathetic (CPI) indices from RR-interval dynamics. PINAD uses a temporal convolutional network to learn the relationship between RR-interval sequences and physiologically derived reference CSI and CPI. The model was jointly trained on two datasets involving cold pressor and cold face stimulation, representing sympathetic- and parasympathetic-dominant challenges, respectively. We then evaluated the trained model on two independent datasets involving postural changes and facial cooling, without further training. Across slow tilt, fast tilt, and active standing, PINAD-CSI consistently increased while PINAD-CPI decreased, consistent with the expected autonomic responses to postural changes. Moreover, PINAD-derived measures showed more consistent responses than conventional spectral measures, including low-frequency and high-frequency measures. During facial cooling, PINAD-CPI increased, consistent with greater parasympathetic modulation. In contrast, PINAD-CSI decreased while low-frequency spectral measure showed an opposite trend, highlighting differences in their responses to autonomic challenges. These findings demonstrate that PINAD can capture expected changes in cardiac autonomic responses across independent cohorts and physiological challenges. Thus, PINAD may provide a useful approach for characterizing sympathetic- and parasympathetic-related cardiac dynamics from RR-interval recordings.

## Introduction

Heart rate variability is a widely used measure to reflect cardiovascular physiology, autonomic function, and cognitive processing in the human brain^1,2^. The autonomic nervous system has two major branches: the sympathetic and parasympathetic nervous systems^3-5^. Sympathetic activity prepares the body to respond to physical or psychological demands. Its activation is typically accompanied by an increased heart rate, faster breathing, and changes in vascular tone. In contrast, parasympathetic activity promotes rest, recovery, and energy conservation. It generally slows the heart rate and helps the body return to a stable physiological state^3^. These peripheral cardiovascular responses are regulated by a distributed set of brain regions, including the medial prefrontal cortex, anterior cingulate cortex, insula, amygdala, hypothalamus, and brainstem nuclei^6,7^. Together, these brain regions form the central autonomic network, which provides the neural basis for central regulation of autonomic function^8,9^.

Frequency-domain analysis has long been used to derive measures of cardiac autonomic modulation by quantifying the rate of oscillations at different frequencies, including low-frequency (LF, 0.04-0.15Hz) and high-frequency (HF, 0.15-0.40Hz) components^1,10^. Within this framework, HF power is considered to reflect predominantly parasympathetic modulation, whereas LF power has been interpreted as a marker of sympathetic activity^1,10^. Growing evidence shows that these frequency bands do not provide a direct separation of the two autonomic branches^11,12^. Studies comparing LF power with sympathetic nerve activity found no consistent relationship between the two^13,14^. Furthermore, pharmacological studies have shown that LF power does not consistently track changes in sympathetic activation^15,16^. These findings push us to evaluate the physiological meaning of the frequency-based approach. Current evidence indicates that LF power has a mixed origin and could be shaped by both sympathetic and parasympathetic effects^11,12^. Thus, changes in LF power cannot be attributed to changes in sympathetic activity alone. The mixing effect limits the ability of conventional spectral methods to distinguish sympathetic from parasympathetic modulation.

This limitation has motivated the development of alternative approaches that do not rely on fixed frequency bands. Several non-spectral approaches have been developed to estimate sympathetic and parasympathetic activity separately from heartbeat dynamics. For example, Toichi et al. derived a cardiac parasympathetic index (CPI) and a cardiac sympathetic index (CSI) from the geometry of the Poincaré plot^17^. Both measures were sensitive to autonomic changes induced by drugs, such as atropine and propranolol. Even though this study provided an important pharmacological test, it only examined responses to acute autonomic blockade rather than naturally occurring changes in autonomic regulation. Valenza et al. defined the CPI and CSI through an orthonormal Laguerre expansion of heartbeat history^18^. CPI and CSI tracked the expected responses across postural change, lower-body negative pressure, and handgrip protocols. However, most of these validations were based on whether the measures changed in the expected direction during an autonomic challenge. Such responses have not established physiological specificity. In a preliminary study of 12 healthy adults, CSI changed with increasing head-up tilt but was not correlated with any measure of muscle sympathetic nerve activity^19^. CPI was also unrelated to respiratory sinus arrhythmia. These inconsistent research findings prompt us to reassess whether these measures can sensitively reflect specific aspects of autonomic function. More recently, Candia-Rivera et al. proposed robust, time-resolved CSI and CPI estimates based on changes in Poincaré plot geometry^20^. The method combines heart rate and heart rate variability information and is computationally simpler than the Laguerre-based approach. These cardiac measures reproduced the expected responses to cold-pressor and postural challenges and showed associations with concurrent blood pressure changes. Nevertheless, the method was evaluated in relatively small samples and did not include direct neural recordings as physiological reference measures. Even though these approaches provide useful computational measures of cardiac autonomic dynamics, it remains unclear whether they specifically capture the activity of each autonomic branch and generalize across independent cohorts. In this study, we developed physiology-informed neural autonomic disentanglement (PINAD), a physiology-informed neural framework to estimate CSI and CPI from RR-interval dynamics. Rather than relying exclusively on predefined features, PINAD can identify distributed temporal representations that reflect subtle variations in the organization of RR dynamics. Thus, PINAD provides a complementary approach for characterizing the richer temporal structure of RR dynamics and for testing the robustness of these patterns across physical conditions. We first derived the reference CSI and CPI proposed by Candia-Rivera et al.^20^ and jointly trained PINAD on two datasets involving distinct autonomic challenges, including cold pressor stimulation^21^, which primarily elicits sympathetic responses, and cold face stimulation^22^, which mainly elicits parasympathetic responses. Both CSI and CPI from each dataset were used as training targets, allowing the model to learn their relationships with RR-interval dynamics across different physiological conditions. The trained model was then applied to two independent datasets^23,24^ involving tilt table and cold face stimulation to evaluate whether it could reproduce the expected autonomic responses to post and facial cooling. We also compared the model-derived CSI and CPI estimates with conventional LF and HF measures. Our deep-learning framework learns nonlinear temporal patterns from continuous RR dynamics that may not be fully captured by fixed equations or short-window summaries. We further investigated whether these learned representations could generalize across independent cohorts and physiological challenges. Taken together, this study provides a feasible computational framework for future studies involving larger multimodal frameworks that model interactions among cardiac autonomic dynamics, brain activity, and other physiological signals.

## Material and methods

### Training datasets

Cold pressor dataset^21^: We used the publicly available cold pressor dataset^21^ to train PINAD to identify sympathetic responses to cold stress. In this dataset, electrocardiogram signals were recorded during three cold pressor trials per individual. Each trial consisted of a 5-min resting period, followed by 3min of hand immersion in ice water (0°C) and 2min of recovery in warm water (32°C). For model training, we extracted a 280-s segment from each trial, spanning 155s before to 125s after cold stimulus onset. Trials were included if at least one heartbeat was detected within the first and last 5s of the extracted segment. A total of 57 trials from 20 individuals met these criteria, including 18 individuals with three trials, one with two trials, and one with a single trial.

Cold face 1 dataset^22^: We used this public dataset to train PINAD to identify parasympathetic responses to facial cooling. We included 14 individuals who participated in an experiment combining cold face stimulation with the Montreal Imaging Stress Task. Specifically, each individual completed up to three cold face trials; after excluding three trials for electrocardiogram quality, 39 trials were retained. This task consisted of three phases, each beginning with a 1-min baseline period followed by a 2-min cold face intervention. During the intervention, a cooling mask (-1°C) was applied to the face while individuals remained seated and breathed normally. Electrocardiogram signals were continuously recorded throughout the experiment.

### Test datasets

Tilt table dataset^23^: We used the publicly available postural tilt dataset to evaluate the generalizability of PINAD to sympathetic responses induced by postural changes. The dataset contains electrocardiogram recordings from ten healthy individuals who underwent six postural transitions in randomized order: two slow head-up tilts (50s from 0° to 75°), two rapid head-up tilts (2s from 0° to 75°), and two active stand-ups. Each intervention lasted 3min. We retained six postural transitions per individual. After excluding three individual-protocol pairs with RR-interval gaps, 54 trials were analyzed (slow tilt n = 10, fast tilt n = 9, active standing n = 8).

Cold face 2 dataset^24^: This dataset was used to evaluate the generalizability of PINAD to parasympathetic responses elicited by facial cooling. 24 healthy individuals underwent two experimental sessions. During each session, electrocardiogram signals were recorded during a 10-min supine resting period, followed by 3 min of facial cooling using an ice-water bag (about 0°C) placed over the forehead, eyes, and cheeks. This study focused on autonomic responses during the first 2min of facial cooling. For the present analysis, we included 18 healthy controls from Visit 1 who met the data quality and analysis requirements. **RR-interval definition**

For each dataset, we used the XQRS algorithm implemented in the WFDB package^25^ to detect R-peaks, followed by visual inspection of the electrocardiogram signals and RR interval series. We defined the RR interval as the time interval between two consecutive R-peaks. Across all datasets, we removed non-finite RR intervals and intervals outside the range of 0.3-2s^26,27^ and only retained monotonic timestamps without duplicates. The resulting RR-intervals were used for generating CSI and CPI.

### Reference CSI and CPI

Following the method of Candia-Rivera et al.^20^, we derived robust time-resolved CSI and CPI from the RR-interval time series in two training datasets. Briefly, successive RR intervals were used to construct local Poincaré representations^28,29^, from which standard deviations of RR intervals (SD_1_, SD_2_^30^), and the centroid distance were estimated within 15-s sliding time windows and combined to obtain CSI and CPI. The resulting trajectories were standardized relative to each trial’s pre-onset baseline within each trial and served as the reference targets for PINAD, which was trained to estimate CSI and CPI from the preceding 60s of RR-interval dynamics. More details are provided in the Supplementary Information.

### PINAD input

Based on two training datasets, PINAD was designed to learn the relationship between RR-interval dynamics and the reference CSI and CPI trajectories described above. For each time point, we resampled RR intervals at 4Hz, resulting in a sequence of 240 time points. To represent complementary aspects of cardiac dynamics, each sequence contained three input channels: the RR interval itself, the RR interval normalized relative to the individual’s pre-onset baseline, and the successive change in the baseline-normalized RR interval. These channels provided information about absolute cardiac timing, deviations from the individual’s baseline, and short-term temporal changes in RR dynamics. The three-channel sequence was processed using a temporal convolutional network, which was designed to capture temporal patterns across the full 60-s input window. PINAD contained two structurally identical but independently parameterized branches, one estimating CSI and the other estimating CPI. The two branches did not share trainable parameters, allowing the sympathetic- and parasympathetic-related activity to be learned separately (Figure 1). Details are provided in the Supplementary Information.

**Figure 1.**
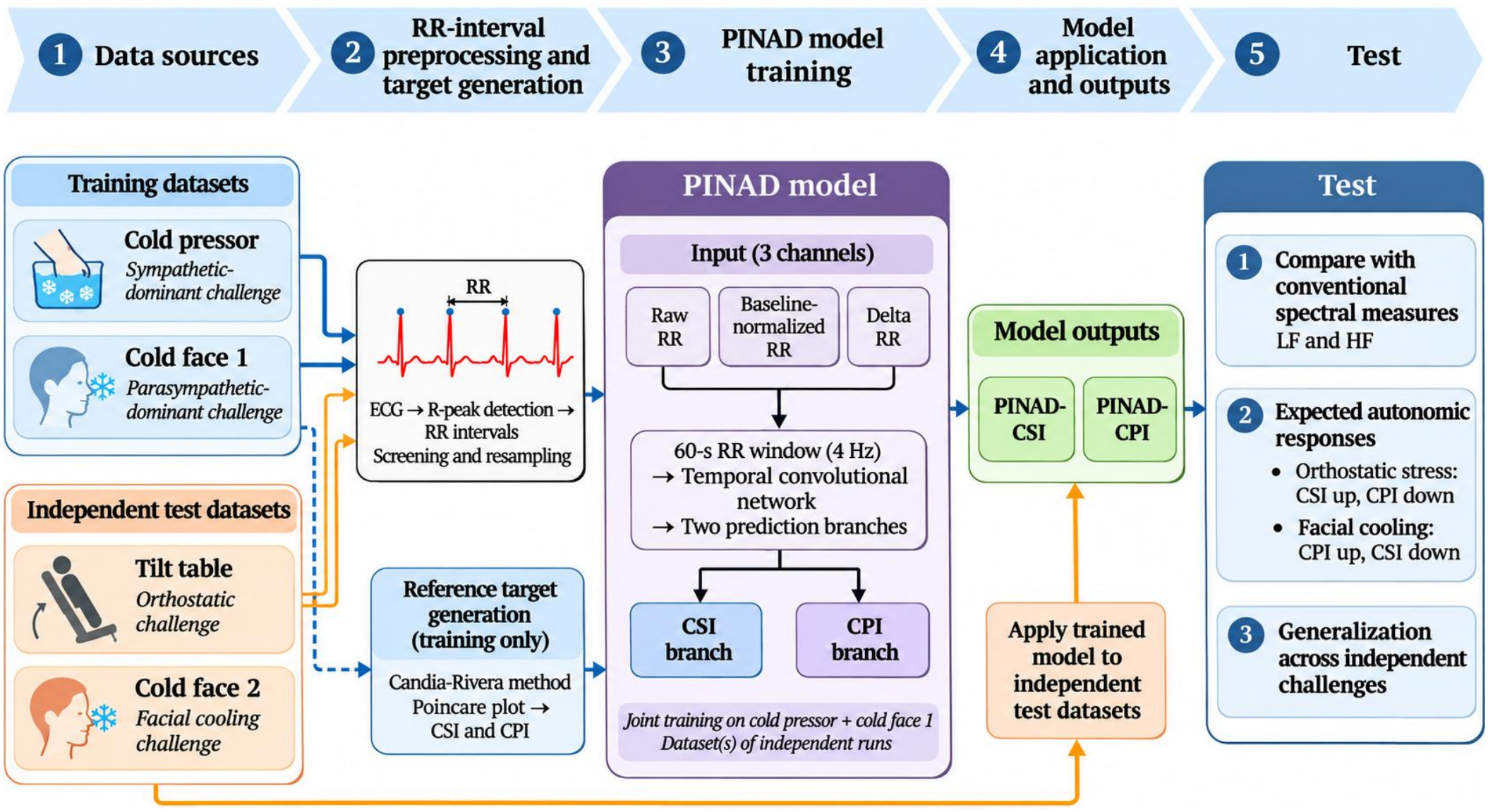
Study pipeline of this study.

### PINAD training

PINAD was jointly trained on the cold pressor and cold face 1 datasets to learn the mapping from RR-intervals to the reference CSI and CPI, using both targets from each dataset. Training samples consisted of 60-s RR-interval windows paired with the corresponding reference CSI and CPI values. Model development was performed at the individual level, such that all windows from a given individual remained within the same training or test subset. Training duration was determined by early stopping on an inner validation subset within each of five individual-level held-out folds. For each random seed, the median selected epoch count across folds was used for final training (11, 8, and 8 epochs, respectively). The models were then reinitialized and refitted using all individuals from both training datasets. Three independently initialized PINAD models were trained on the combined cold pressor and cold face 1 datasets, and their predictions were averaged to obtain the final estimates (Figure 1). Details of the training procedure are provided in the Supplementary Information.

### PINAD output

Within each branch, the learned temporal representation was combined with summary features describing RR dynamics over short-, intermediate-, and full-window time scales. The combined representation was then passed through a prediction head to generate the corresponding CSI or CPI estimate. Thus, PINAD maps the same RR-interval input into two independently learned autonomic representations, including PINAD-CSI and PINAD-CPI (Figure 1). More details provided in the Supplementary Information.

### Applying PINAD to test datasets

To evaluate the generalizability of PINAD beyond the training datasets, the model was applied to two independent test datasets that were not used during model training. Specifically, the trained model was applied to the tilt table dataset^23^ to assess its ability to capture autonomic responses to postural changes, which primarily increases sympathetic activity. The model was also applied to the cold face 2 dataset^24^ to evaluate its ability to capture parasympathetic responses to facial cooling. Both CSI and CPI were estimated from RR intervals in each test dataset. Model weights and scaling parameters derived from the training data were kept unchanged during testing (Figure 1).

### LF and HF measures

To provide conventional heart rate variability measures for comparison with PINAD, we calculated LF and HF components from the same RR-interval data. RR intervals were resampled at 4Hz and analyzed using the original pseudo-Wigner-Ville distribution to obtain time-resolved spectral estimates^20,31,32^. The analysis incorporated RR-interval data surrounding each experimental condition to minimize spectral artifacts caused by signal truncation at the condition boundaries. LF and HF were defined over the conventional frequency ranges of 0.04-0.15Hz and 0.15-0.40Hz, respectively^10^. The LF and HF components were analyzed separately and compared with PINAD-CSI and PINAD-CPI, respectively, in their ability to capture expected autonomic responses to physiological challenges.

### Evaluating autonomic condition responses

We evaluated whether PINAD and conventional spectral measures captured the expected autonomic responses to postural changes and facial cooling by examining within-individual changes between experimental conditions. For the tilt table dataset, the response was calculated as the median post-change value (+30 to +110s) minus the median pre-change value (-90 to -30s). For each individual and tilt protocol, the two repeated trials were summarized by their median response. For the cold face 2 dataset, we analyzed one face-cooling trial from each of 18 healthy controls. Autonomic responses were evaluated using resting estimates from -120 to -15s and cooling estimates from +65 to +105s relative to stimulus onset. These time windows ensured that each 60-s model input was entirely contained within the corresponding experimental condition. The cooling period included nine scheduled estimates at 5-s intervals. For each individual and marker, the response was calculated as the median cooling value minus the median resting value, standardized over the entire analyzed segment. Positive values indicated increases during facial cooling. For both datasets, we also recorded the number of individuals showing the expected response direction to assess response consistency across individuals.

### Statistical analysis

We performed all statistical analyses at the individual level. First, we used two-sided Wilcoxon signed-rank tests to determine whether each measure showed a significant condition-related response. For the tilt table dataset, each individual contributed one response per protocol, calculated as the median response across two trials. For the cold face 2 dataset, each individual contributed one response calculated as the difference between the median cooling and resting values, normalized by the entire segment. Statistical significance was assessed after Bonferroni correction for multiple comparisons across the four measures, including PINAD-CSI, PINAD-CPI, LF and HF. The direction of the responses was examined to determine whether significant changes were consistent with the expected physiological responses. Second, we compared PINAD-derived measures with the corresponding spectral measures using two-sided paired t-tests, comparing PINAD-CSI with LF and PINAD-CPI with HF. Bonferroni correction was applied separately to the multiple comparisons within each test dataset, with a significance level of α=0.05.

## Results

### Applying PINAD model to tilt table responses

Across slow tilt, fast tilt, and active standing, the PINAD trajectories showed consistent changes following postural onset (Figure 2). PINAD-CSI increased after the postural change and remained increased during the post-onset period, whereas PINAD-CPI showed the opposite pattern, decreasing after postural onset. These reciprocal changes were observed across all three postural challenges, although their temporal profiles were different according to the speed and nature of the postural transition.

**Figure 2.**
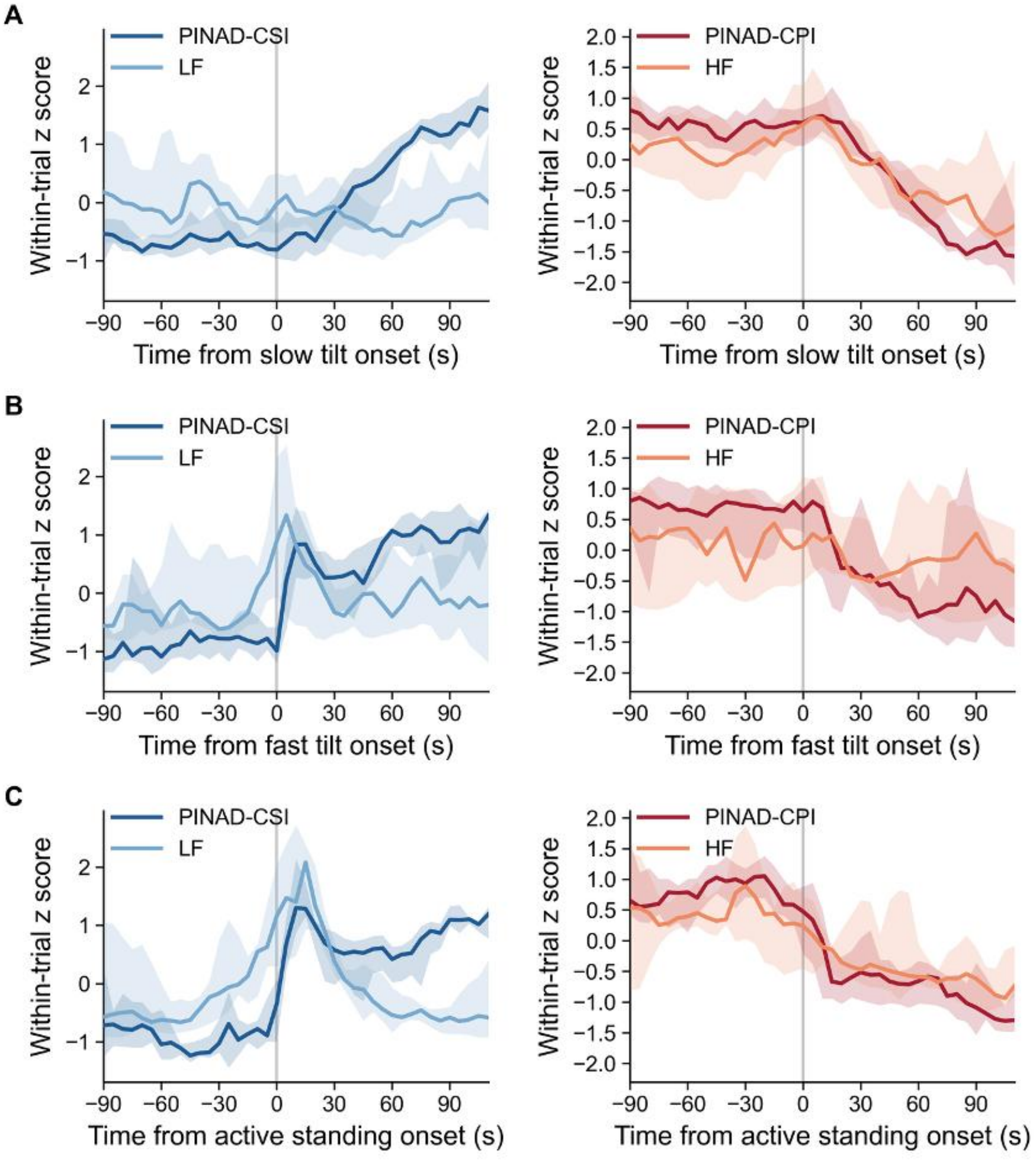
Trajectories of autonomic responses during tilt table trials. Trajectories of PINAD-derived cardiac autonomic indices and conventional spectral measures are shown for slow tilt (A), fast tilt (B), and active standing (C). Left panels compare PINAD-CSI with LF, and right panels compare PINAD-CPI with HF. Lines represent group median trajectories, and shaded areas indicate pointwise 95% confidence intervals obtained by bootstrapping individuals. Time zero marks the onset of postural change. All measures were standardized within each trial and are shown in within-trial z-score units. Abbreviations: CSI, cardiac sympathetic index; CPI, cardiac parasympathetic index; LF, low-frequency power; HF, high-frequency power.

PINAD-CSI increased in 10/10, 8/9, and 8/8 individuals, separately for slow tilt, fast tilt, and active standing. PINAD-CPI decreased in 10/10, 8/9, and 8/8 individuals, respectively (Figure 3). Both PINAD-CSI and PINAD-CPI outputs showed significant expected responses in all three postural conditions after Bonferroni correction (p_Bonferroni_<0.05 and Supplementary Table 1), indicating that autonomic representations generalized to different forms of postural stress.

**Figure 3.**
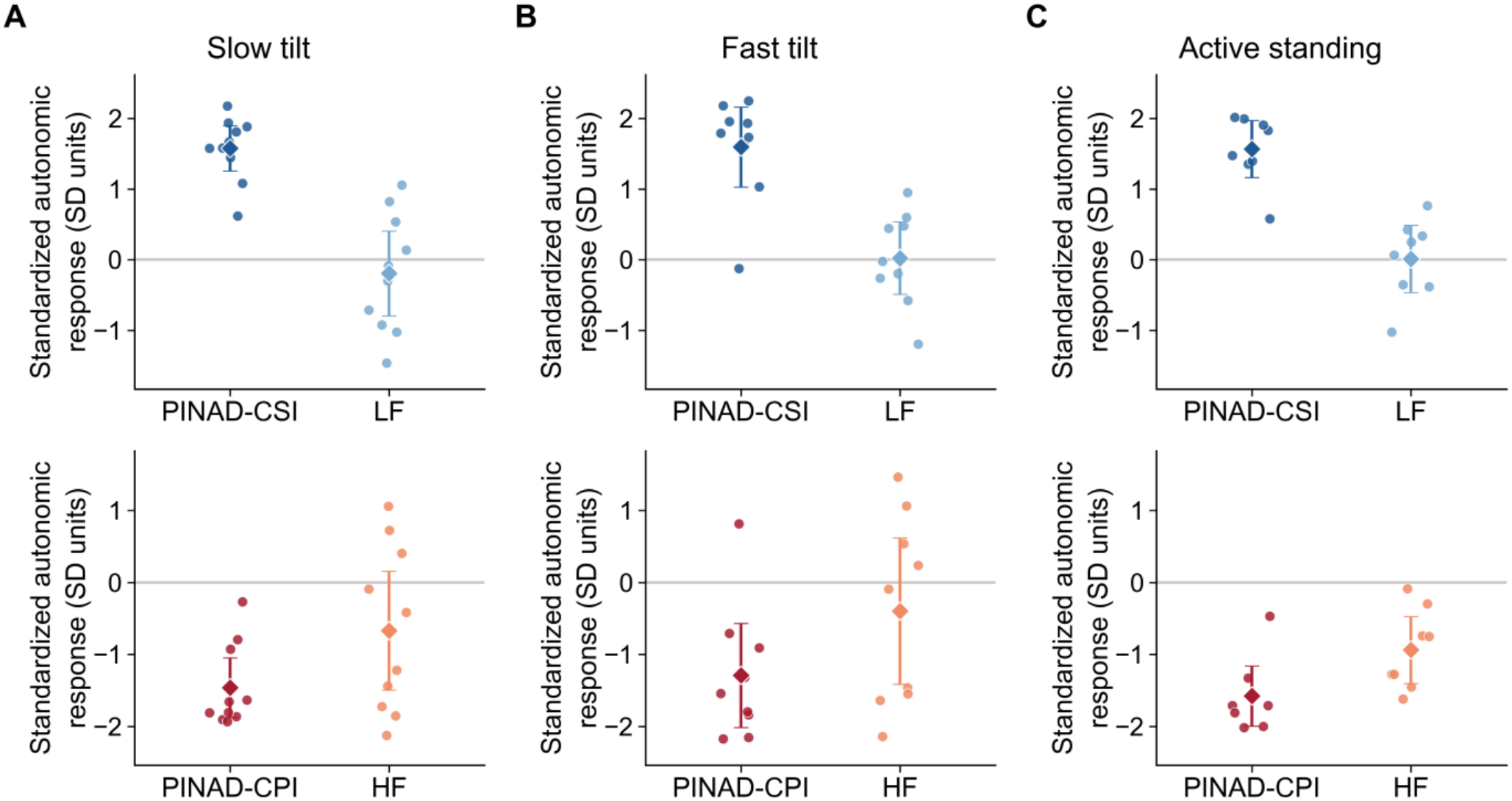
Individual-level autonomic responses to postural changes. Individual-level condition effects are shown for slow tilt (A), fast tilt (B), and active standing (C). The top rows compare PINAD-CSI with LF, and the bottom rows compare PINAD-CPI with HF. Each colored point represents one individual’s response. Diamonds indicate group means, with error bars showing nominal 95% confidence intervals. Condition effects were calculated as the postural-change value minus the pre-onset value after within-trial standardization. Abbreviations: CSI, cardiac sympathetic index; CPI, cardiac parasympathetic index; LF/HF, low-/high-frequency measures.

The conventional spectral measures showed less consistent responses. LF increased in only 4/10, 4/9, and 5/8 individuals during slow tilt, fast tilt, and active standing, respectively, and did not show a significant expected response in any condition (p_Bonferroni_>0.05 and Figure 3 and Supplementary Table 1). HF decreased in 7/10, 5/9, and 8/8 individuals and reached significance only during active standing (p_Bonferroni_=0.031, Figure 3 and Supplementary Table 1). Thus, the PINAD-derived measures more consistently captured the expected sympathetic-like and parasympathetic-like responses across the three postural challenges.

Paired t-test between PINAD and the corresponding spectral measures reached significance after Bonferroni correction (p_Bonferroni_<0.05, Figure 3 and Supplementary Table 2). Specifically, PINAD-CSI showed significantly greater standardized responses in the expected physiological direction than LF during slow tilt (p_Bonferroni_=2.11x10^-3^), fast tilt (p_Bonferroni_=3.20x10^-3^), and active standing (p_Bonferroni_=1.36x10^-3^), and no significant differences were observed between PINAD-CPI and HF across all trials (p_Bonferroni_>0.05, Figure 3 and Supplementary Table 2).

### Applying PINAD model to cold face responses

The PINAD trajectories showed a consistent shift around the onset of cold face stimulation across all individuals (Figure 4). PINAD-CSI transitioned to lower values after stimulation, whereas PINAD-CPI showed the opposite pattern, increasing after stimulation and remaining higher throughout much of the post-onset period. Despite short-term fluctuations, these reciprocal trajectories were consistent with the expected parasympathetic increase and sympathetic decrease during the cold face challenge.

**Figure 4.**
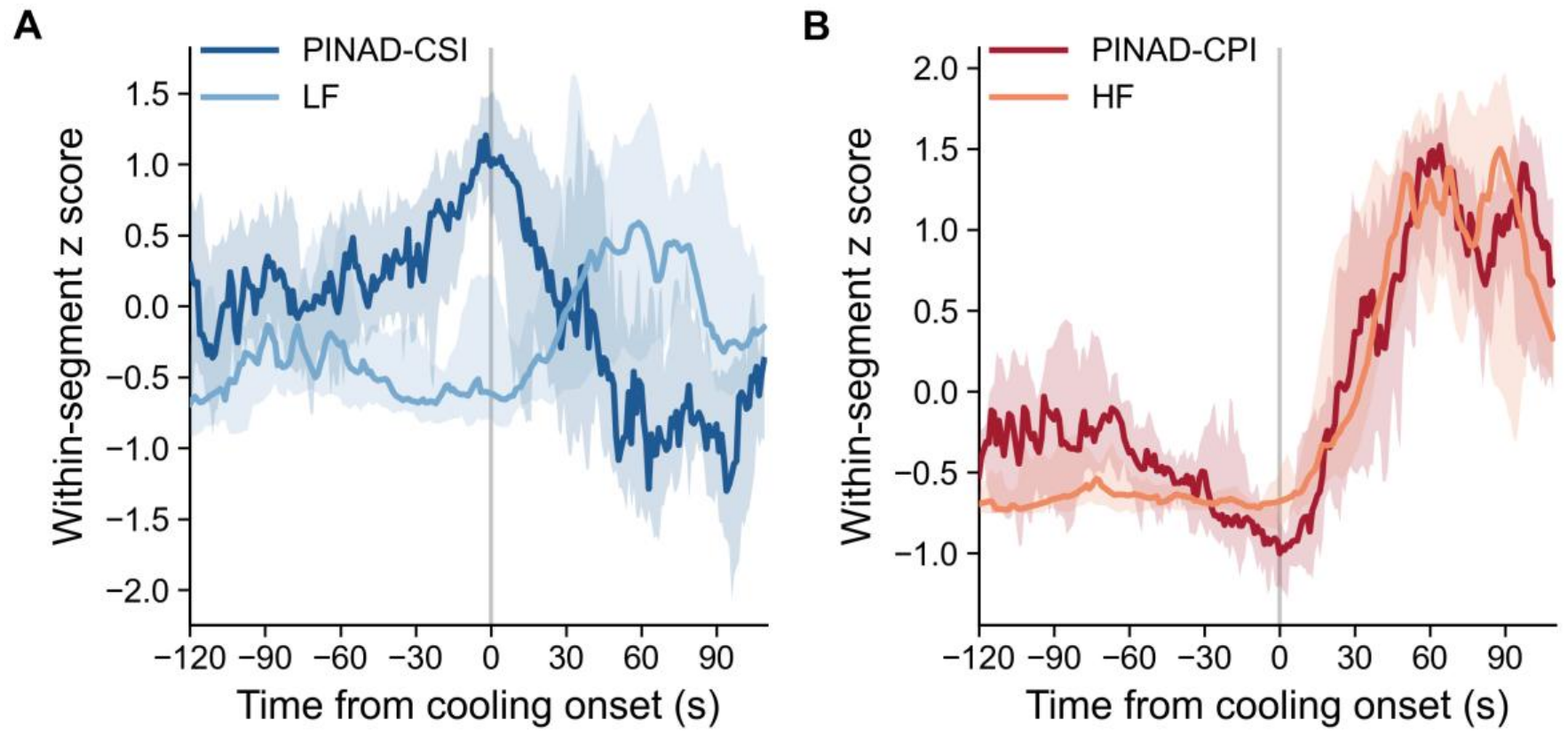
Trajectories of autonomic responses during the cold face trial. Trajectories of PINAD-derived cardiac autonomic indices and spectral measures are shown before and after cold face stimulation. Left panels compare PINAD-CSI with LF, and right panels compare PINAD-CPI with HF. Lines represent group median trajectories, and shaded areas indicate pointwise 95% confidence intervals obtained by bootstrapping individuals. Time zero marks the onset of facial cooling. All measures are shown in within-segment z-score units. Abbreviations: CSI, cardiac sympathetic index; CPI, cardiac parasympathetic index; LF, low-frequency power; HF, high-frequency power.

In the cold face trial, both PINAD outputs consistently reproduced the expected autonomic responses in most individuals. Specifically, PINAD-CSI decreased in 14/18 individuals, whereas PINAD-CPI increased in 16/18 individuals (Figure 5). Both responses were significant after Bonferroni correction (p_Bonferroni_<0.05, Supplementary Table 3), indicating that autonomic representations can be transferred to an independent dataset.

**Figure 5.**
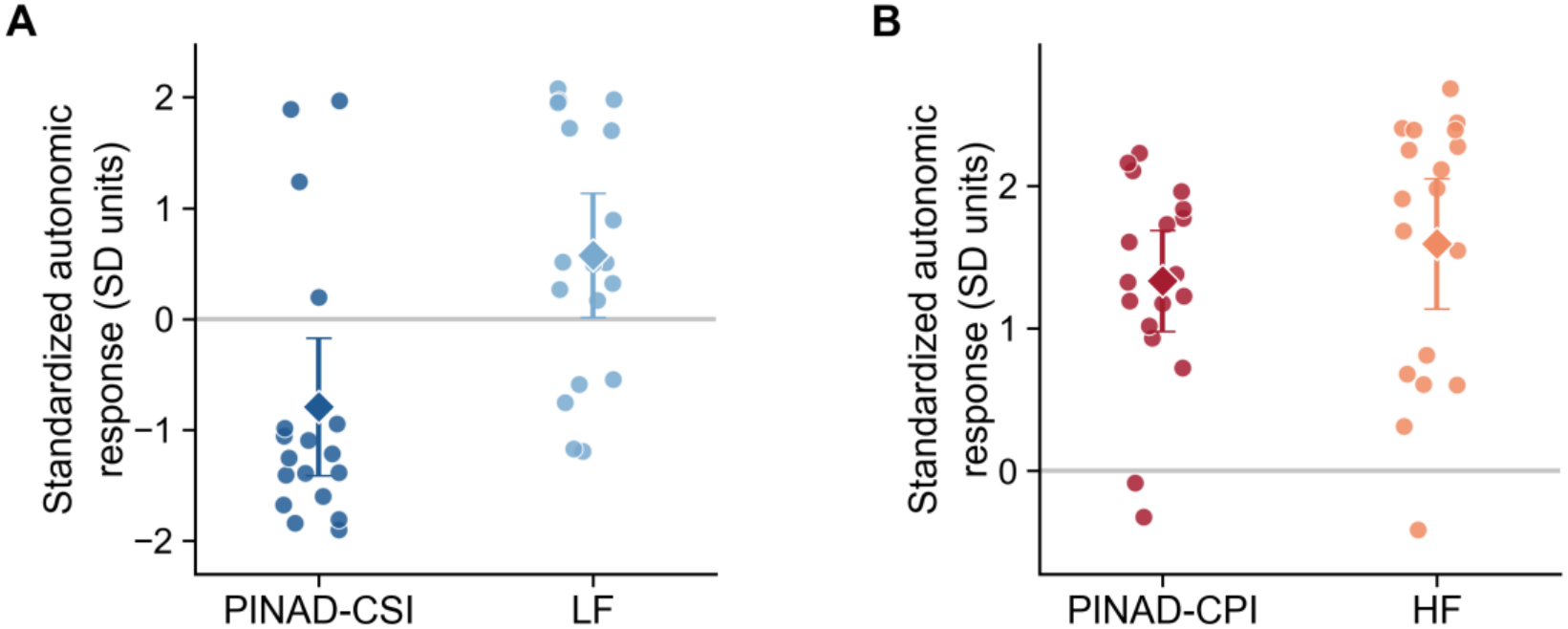
Individual-level autonomic responses to the cold face stimulation. Individual-level changes in PINAD-derived cardiac autonomic measures and spectral measures are shown for the cold face trial. Left panel compares PINAD-CSI with LF, and right panel compares PINAD-CPI with HF. Each colored point represents the condition response of one individual. Diamonds indicate group means, with error bars showing nominal 95% confidence intervals. For each individual and marker, condition responses were calculated as the post-stimulation value minus the resting value, divided by the entire segment. Abbreviations: CSI, cardiac sympathetic index; CPI, cardiac parasympathetic index. LF/HF, low-/high-frequency.

The conventional spectral measures showed less consistent responses. LF decreased in only 5/18 individuals and showed no significant expected responses (p_Bonferroni_>0.05), whereas HF detected a significant increase (p_Bonferroni_=9.2x10^-5^, Supplementary Table 3). Following cold face stimulation, PINAD-CPI and HF showed similar temporal patterns, with both measures increasing to comparable levels after stimulus onset (p_Bonferroni_=0.43, Figure 5). In contrast, PINAD-CSI and LF showed opposing responses to facial cooling (Figure 5). PINAD-CSI showed a decrease following stimulus onset, whereas LF increased over the same period. The signed standardized response was significantly more negative for PINAD-CSI than for LF (p_Bonferroni_=0.01 and Supplementary Table 4), consistent with a stronger response in the hypothesized direction for PINAD-CSI.

## Discussion

In this study, we developed PINAD to estimate cardiac sympathetic and parasympathetic measures from RR-interval dynamics. PINAD was jointly trained on two datasets involving distinct autonomic challenges, cold pressor and cold face stimulation, using both CSI and CPI as training targets. The trained model was then evaluated on two independent datasets involving postural changes and facial cooling, without further model training or adjustment. Across slow tilt, fast tilt, and active standing, PINAD-CSI consistently increased while PINAD-CPI decreased, in line with the expected autonomic responses to postural changes. Compared with conventional spectral measures, PINAD-CSI showed more consistent responses than LF, whereas PINAD-CPI and HF showed less pronounced differences. During facial cooling, PINAD-CPI and HF showed similar increases, consistent with greater parasympathetic modulation. In contrast, PINAD-CSI decreased following stimulation, while LF showed an opposite trend. These findings indicate that our PINAD framework can capture changes in cardiac autonomic responses across independent experimental conditions and suggest that temporal patterns learned from RR intervals can generalize beyond the physiological challenges used for model training.

An important feature of PINAD is its ability to learn temporal patterns directly from RR-interval sequences rather than relying on predefined frequency bands. Conventional spectral measures quantify RR-interval fluctuations within fixed frequency ranges, which may contain overlapping sympathetic and parasympathetic effects^11,12^. In contrast, PINAD uses a temporal convolutional network^33^ to learn the relationship between continuous RR-interval dynamics and physiologically derived CSI and CPI estimates^20^. The model incorporates three complementary representations of each 60-s RR-interval sequence, including absolute RR intervals, baseline-normalized RR intervals, and their successive changes. This design allows the model to consider both the overall pattern of cardiac timing and its short-term fluctuations when estimating autonomic measures. Another important aspect of our approach is the joint training strategy. Rather than training separate models on sympathetic- and parasympathetic-dominant challenges, we combined the cold pressor and cold face 1 datasets for training. This exposed the model to RR-interval patterns associated with different autonomic conditions during training, potentially reducing its dependence on the characteristics of a single experimental protocol. The ability of the trained model to reproduce expected autonomic responses during independent postural and facial cooling challenges suggests that the learned relationships were not restricted to the training conditions. In particular, the more consistent responses of PINAD-CSI relative to LF may reflect the ability of the neural network to capture aspects of RR-interval dynamics that are not fully represented by conventional frequency-domain measures. Further analyses are needed to determine which temporal features contribute most strongly to the predictions and whether joint training provides measurable advantages over training on individual autonomic challenges^34^.

Our findings also extend previous efforts to characterize sympathetic and parasympathetic cardiac modulation from heartbeat dynamics. Early work by Toichi et al.^17^ introduced Poincaré plot-derived measures of cardiac sympathetic and vagal modulation, which were evaluated using pharmacological autonomic blockade. Valenza et al.^18^ subsequently developed a Laguerre expansion-based framework to estimate sympathetic and parasympathetic activity from heartbeat history, demonstrating that the resulting measures followed expected physiological responses across several autonomic challenges. However, a subsequent study found that the sympathetic index was not significantly correlated with directly measured muscle sympathetic nerve activity during head-up tilt^19^, highlighting the challenge of establishing physiological specificity from heartbeat dynamics alone. More recently, Candia-Rivera et al.^20^ proposed a computationally efficient approach for deriving time-resolved cardiac sympathetic and parasympathetic indices from Poincaré plot geometry. Their study demonstrated that these measures captured expected responses to cold pressor and postural challenges. Building on this work, we used the CSI and CPI proposed by Candia-Rivera et al. as physiological reference targets for training PINAD. Rather than directly calculating these indices from Poincaré plot geometry, PINAD learned their relationships with RR-interval sequences and was applied to independent datasets without further training. The consistent autonomic responses observed during postural changes and facial cooling suggest that the learned relationships can be generalized across different experimental conditions and cohorts. More importantly, our findings do not establish that PINAD provides more accurate estimates of sympathetic or parasympathetic neural activity than existing methods, as direct autonomic recordings were not available. Instead, our study extends previous physiological validation of heartbeat-derived autonomic measures by demonstrating that a neural network trained on these reference measures can reproduce expected cardiac autonomic responses in independent datasets. In addition, our PINAD framework provides a basis for its potential application to settings where experimentally induced autonomic challenges are not feasible. For example, PINAD may offer a means of deriving separate sympathetic- and parasympathetic-related indices from spontaneous RR-interval fluctuations.

The tilt table dataset^23^ provided an opportunity to examine whether PINAD could capture sympathetic responses to different forms of postural changes. Although slow tilt, fast tilt, and active standing differ in the speed and nature of postural transitions, all three protocols are associated with cardiovascular adjustments that involve sympathetic activation and parasympathetic withdrawal. Across these protocols, PINAD-CSI showed an increase in almost all individuals, whereas LF showed less consistent responses, with fewer than half of the individuals showing an increase during slow and fast tilt. The standardized responses were also significantly greater for PINAD-CSI than for LF across all three protocols. These findings are consistent with previous studies questioning the use of LF power as a specific marker of cardiac sympathetic activity^35^. For example, Goldstein et al.^11^ suggested that LF power may reflect baroreflex-mediated modulation of cardiac autonomic outflow rather than sympathetic activity itself. Similarly, Kingwell’s study^14^ found that LF power did not consistently correspond to direct measures of sympathetic nerve activity. Given that postural changes engage both autonomic branches and baroreflex mechanisms, LF power may reflect a combination of physiological influences rather than a consistent increase in sympathetic modulation. In contrast, PINAD-CSI may be more sensitive to changes in RR-interval dynamics associated with postural changes, although its physiological specificity remains to be established. For parasympathetic-related responses, PINAD-CPI decreased in nearly all individuals across the three protocols, consistent with the expected withdrawal of cardiac vagal modulation. HF also generally decreased following postural changes, although its responses were less consistent during slow and fast tilt. Unlike the comparison between PINAD-CSI and LF, however, the standardized responses of PINAD-CPI and HF did not differ significantly after correction for multiple comparisons. This finding is consistent with the established association between HF power and cardiac vagal modulation and suggests that HF remains a useful measure of parasympathetic-related changes during postural challenges^36^. Together, these results indicate that the differences between PINAD and conventional spectral measures were more pronounced for sympathetic-related than for parasympathetic-related responses.

The cold face 2 dataset^24^ provided further evidence of the ability of PINAD to capture distinct cardiac parasympathetic responses in an independent cohort. Facial cooling is known to elicit a strong cardiac parasympathetic response, typically accompanied by increased vagally mediated heart rate variability^22^. Consistent with these physiological responses, PINAD-CPI increased in almost all individuals following facial cooling, with a temporal pattern similar to that of HF power. This finding suggests that both measures were sensitive to parasympathetic-related changes during facial cooling. Interestingly, PINAD-CSI decreased in most individuals, whereas LF showed an opposite response, increasing following stimulation. Thus, PINAD-CSI and PINAD-CPI showed opposing trajectories, while conventional LF and HF tended to increase together. This finding is particularly relevant given the longstanding interpretation of LF power as an indicator of cardiac sympathetic activity. Previous studies have shown that LF power is affected by both autonomic branches, rather than reflecting sympathetic activity alone^11,24^. In addition, pharmacological blockade studies have demonstrated substantial parasympathetic contributions to LF power^12,16^. Thus, the increase in LF observed during facial cooling may reflect parasympathetic-related or baroreflex-mediated fluctuations rather than a selective increase in cardiac sympathetic activity. In contrast, the reduction in PINAD-CSI, together with the increase in PINAD-CPI, is consistent with a shift toward greater parasympathetic influence and reduced sympathetic-related cardiac modulation. These findings suggest that PINAD may distinguish different components of cardiac autonomic dynamics that are not separated by conventional frequency-domain measures. Although direct physiological recordings are needed to establish the autonomic specificity of these indices, the distinct responses of PINAD-CSI and PINAD-CPI provide further support for the use of PINAD to characterize cardiac autonomic regulation across different physiological challenges.

Several limitations should be considered when interpreting our findings. First, although PINAD was evaluated using two independent test datasets, the sample sizes were relatively small, particularly for the tilt-table and cold face 2 experiments. Larger studies involving more diverse populations and physiological conditions are needed to establish the robustness and generalizability of the model. Second, PINAD was trained using reference CSI and CPI^20^ derived from RR intervals rather than direct measurements of sympathetic and parasympathetic neural activity. Although the model reproduced the expected autonomic responses to different physiological challenges, these findings do not establish the physiological specificity of its outputs. Future studies incorporating direct autonomic measurements, such as muscle sympathetic nerve activity, together with blood pressure and respiratory recordings, would clarify the physiological processes reflected by PINAD-derived measures. Third, the training and test datasets differed in their experimental protocols, recording conditions, and autonomic challenges, which may have introduced variability in the observed responses. Finally, although PINAD showed promising results across experimentally induced autonomic challenges, its application to spontaneous autonomic fluctuations during resting conditions remains to be established. Further validation using resting-state recordings and longer continuous physiological measurements will be important to determine whether PINAD can reliably characterize sympathetic- and parasympathetic-related cardiac dynamics without external stimulation.

## Conclusions

In conclusion, we developed PINAD, a physiology-informed neural network framework for estimating cardiac sympathetic and parasympathetic indices from RR-interval dynamics. By jointly training on datasets involving sympathetic- and parasympathetic-dominant challenges, PINAD captured expected autonomic responses across independent postural and facial cooling experiments without further model training. Compared with conventional spectral measures, PINAD-derived measures showed more consistently captured changes in the expected autonomic responses. These findings support the potential of PINAD to characterize distinct components of cardiac autonomic regulation from heartbeat dynamics. With further physiological validation, this framework may provide a useful approach for investigating sympathetic- and parasympathetic-related cardiac fluctuations during settings where experimentally induced autonomic challenges are not feasible.

## Code availability

The code is available at https://github.com/zshalab/PINAD.

## Acknowledgements

This research was supported by the ASPIRE grant (135800-26-74637) from the University of South Carolina.

